# Genome-wide insights into the genetic diversity and population structure of *Pinus pinaster* in Portugal

**DOI:** 10.64898/2026.12.18.775243

**Authors:** Ana Vila-Verde, Vera Inácio, Carmen Santos, Ana Isabel Carvalho, Maria João Gaspar, Ana Pereira, Sara Tedesco, Isabel Carrasquinho, Célia M. Miguel

## Abstract

Maritime pine (*Pinus pinaster* Ait.) is an ecologically and economically important forest tree species in southwestern Europe, playing a key role in Mediterranean forest ecosystems and supporting valuable forestry and wood-based industries. Previous research has been conducted on the genetic diversity and population structure of this species across its natural distribution range. However, Portuguese populations are underrepresented in existing genomic datasets and insufficiently characterised. This study aimed to better understand the genetic diversity of Portuguese maritime pine and to ensure its adequate representation in conservation and breeding strategies by assessing genome-wide genetic diversity, investigating population structure and comparing it with previously described genetic patterns across the species’ range, and identifying candidate loci associated with natural selection. Individuals from seven provenance regions (PNB1-PNB7) were genotyped with the Axiom 4TREE SNP array, yielding 6,647 polymorphic SNPs across 433 individuals. Low levels of genetic differentiation were observed among provenance regions, with population structure analysis identifying four genetic clusters, with no clear correspondence to provenance. Comparisons with previously characterised genetic patterns across the species’ range revealed that Portuguese provenances were genetically close to the Atlantic Iberian Peninsula and Atlantic France gene pools. However, PNB2 showed the greatest genetic divergence and a distinct genetic composition, potentially reflecting contributions from additional gene pools. Thirteen SNPs exhibited atypical patterns of differentiation, five of which were also identified as common outliers in previous environment association studies, supporting their potential relevance in adaptive processes. Overall, this study expands existing characterisation of maritime pine resources and lays the ground for future breeding efforts integrating genomic and phenotypic data to identify genomic regions associated with traits of interest.

## Introduction

Maritime pine (*Pinus pinaster* Aiton) is an economically and ecologically important conifer native to the western Mediterranean Basin. It is a fast-growing, pioneer and wind-pollinated species, naturally distributed across the Iberian Peninsula, southwestern France, western Italy, the western Mediterranean islands and North Africa (Abad Viñas et al., 2016). Its ecological plasticity allows it to occupy a wide range of environmental conditions, from Atlantic coastal areas and sandy dunes to Mediterranean and continental inland regions, where populations are exposed to contrasting climatic conditions, particularly in terms of temperature, precipitation and summer drought. This broad ecological distribution, together with its history of natural expansion and human-mediated dispersal, has contributed to considerable genetic differentiation across its natural range (Abad Viñas et al., 2016; Bucci et al., 2007; Jaramillo-Correa et al., 2015).

Maritime pine provides multiple ecosystem services and a wide range of forest products. Its wood is an important raw material for the timber industry, while its bark has applications in horticulture and other industrial sectors. In addition, the species has traditionally been exploited for natural resin, which is processed into rosin and turpentine and used in the chemical, pharmaceutical, adhesive and other bio-based industries (Sandim et al., 2022; Soares et al., 2024). It also contributes to soil protection, dune stabilisation, erosion control and the restoration of degraded landscapes (Abad Viñas et al., 2016). Its relevance to the European forest-based bioeconomy has also been reinforced by growing recognition of natural resin as a renewable alternative to fossil-derived raw materials (Delgado-Rodriguez et al., 2025; Soares et al., 2024).

The extensive geographical distribution of *P. pinaster* is associated with substantial intraspecific genetic and ecological variation. Several genetic lineages and geographically structured gene pools have been described throughout its distribution range, reflecting historical demographic events, post-glacial recolonisation, restricted gene flow and adaptation to contrasting environmental conditions (Bucci et al., 2007; Jaramillo-Correa et al., 2015; Theraroz et al., 2024). Historically, different infraspecific classifications have been proposed for *P. pinaster*, recognising geographically differentiated entities that have sometimes been treated as distinct subspecies or geographical races. These include subsp. *atlantica*, associated with the Atlantic coasts of southwestern Europe, including the Iberian Peninsula; subsp. *escarena*, associated with the Mediterranean coasts of southwestern Europe; and subsp. *renouri*, associated with North Africa (Ferrer-Gallego et al., 2023). The distinction between these entities is based mainly on relatively subtle morphological and anatomical traits, whose taxonomic significance remains insufficiently investigated. Consequently, the infraspecific taxonomy of *P. pinaster* remains unresolved, and further research integrating genome-wide genetic data is needed to clarify the extent to which these geographically differentiated entities represent distinct genetic lineages (Ferrer-Gallego et al., 2023).

In Portugal, maritime pine is one of the most important native forest tree species, both in terms of forest area and economic value. While its historical distribution was predominantly associated with coastal areas, the species expanded considerably to mountainous regions through human intervention, particularly from the nineteenth century onwards (Ribeiro et al., 2001). During the twentieth century, extensive afforestation and reforestation programmes, implemented by private landowners and subsequently by the Portuguese Forest Services, contributed substantially to this expansion. However, much of the reproductive material used in twentieth-century afforestation and reforestation programmes was probably from Atlantic origin, potentially contributing to the mixing of genetic material among Portuguese maritime pine populations (Ribeiro et al., 2001). Consequently, present-day genetic patterns in Portuguese populations may reflect not only geographical differentiation but also the effects of human-mediated expansion and genetic mixing.

Previous molecular studies have contributed to the understanding of genetic diversity and population differentiation in Portuguese maritime pine. Ribeiro et al. (2001) analysed 12 Portuguese populations using chloroplast simple sequence repeat markers (cpSSRs), identifying considerable haplotypic diversity within populations but relatively low differentiation among populations and no clear geographical genetic pattern (Ribeiro et al., 2001). In a subsequent study, Ribeiro et al. (2002) combined cpSSR and amplified fragment length polymorphism (AFLP) markers to investigate genetic variation within and between Portuguese and French populations (Ribeiro et al., 2002). Both marker systems were able to differentiate two geographical groups, highlighting the potential of molecular markers to identify provenance-related genetic differences. Later, Plomion et al. (2016) developed a high-density 9K Illumina Infinium SNP array for maritime pine and demonstrated its potential for population genetic analyses, including the identification of highly differentiated markers between Portuguese and French gene pools (Plomion et al., 2016). However, the geographical sampling and marker coverage of these earlier studies limited the comprehensive characterisation of genetic variation and population structure across all Portuguese regions of provenance.

The development of the multispecies Axiom 4TREE SNP array represents an important step towards the genomic characterisation of forest genetic resources (Guilbaud et al., 2020, 2026). The array includes approximately 50,000 SNPs across several forest tree species, including *P. pinaster* (13,407 SNPs), and integrates markers previously identified through exome sequencing and the development of the maritime pine 9K SNP array (Guilbaud et al., 2026; Plomion et al., 2016). Using this array, Theraroz et al. (2024) analysed 10,185 SNPs in 1,481 individuals from 82 populations, identifying substantial genetic structure and several geographically differentiated gene pools (Theraroz et al., 2024). Building on this dataset, Olsson et al. (2025) developed a range-wide genetic baseline comprising 1,579 individuals from 86 populations, representing 45 regions of provenance and 10 gene pools (Olsson et al., 2025). Their study demonstrated the potential of genome-wide SNP data for assigning individuals to different geographical levels, particularly gene pools and regions of provenance. Despite broad geographical coverage, the baseline included only 22 Portuguese individuals from a commercial seed lot sourced locally in Ovar, leaving several provenance regions unrepresented (Olsson et al., 2025). Broader genomic sampling of Portuguese maritime pine using the Axiom 4TREE array is therefore needed to improve baseline reliability and assess genetic diversity across national provenance regions.

Maintaining broad genetic diversity is essential to preserve the adaptive potential of the species and provide the genetic basis for future breeding efforts. In maritime pine, genetic breeding programmes have traditionally focused on growth, stem form and wood production, with molecular tools increasingly contributing to the identification of genetic variation and the development of genomic selection strategies (Gaspar et al., 2009; Isik et al., 2016; Plomion et al., 2016).

More recently, renewed interest in natural resin production has increased the need to identify and select individuals with superior resin-yielding capacity. Resin production is a complex quantitative trait showing substantial genetic variation within and among populations, with studies reporting moderate to high heritability estimates and considerable potential for genetic improvement (Vázquez-González et al., 2021), including in Portuguese maritime pine populations (Almeida, 2023). The integration of genomic characterisation with subsequent phenotypic evaluation is therefore particularly valuable, as it allows the genetic relationships and diversity of candidate breeding material to be assessed before selection for traits of interest.

Within this framework, the Resina Natural Portuguese consortium (RN21) aimed to contribute to the development of the Portuguese natural resin sector. The establishment of a polyclonal maritime pine trial comprising identified individuals from different geographical origins across the species’ distribution range was one of the objectives of this consortium to start a breeding program for resin production. As a first step, 433 *P. pinaster* individuals genotyped using the Axiom 4TREE SNP array were used to characterise genetic diversity and population structure. The current study aims to (i) assess the genome-wide genetic diversity of the identified material; (ii) investigate population structure and genetic differentiation among individuals and Portuguese regions of provenance; (iii) identify genetically differentiated components within the Portuguese material and compare their distribution with previously described genetic patterns across the species’ range; and (iv) identify candidate loci showing signatures of atypical genetic differentiation within the Portuguese material, potentially associated with natural selection. By providing a more extensive genomic assessment of Portuguese maritime pine material, this work is expected to complement existing range-wide datasets, improve the representation of Portuguese genetic resources and contribute to a better understanding of the species’ genetic diversity and its potential value for future genetic improvement.

## Material and Methods

### Plant material and provenance sampling

Needles were collected in early spring from naturally regenerated *P. pinaster* stands across seven Portuguese provenance regions (PNB1–PNB7), as delimited in Despacho n.° 21 419/2003 (Portugal, 2003). Sampling was conducted in public forest areas, and the number of unrelated trees targeted in each provenance region was determined in proportion to the area occupied by *P. pinaster* within each region, based on information compiled at district and municipal levels. Potential sampling sites were first identified through examination of cartographic information and aerial imagery, followed by field surveys to locate areas with natural regeneration. Naturally regenerated trees were selected based on their good morphological conformation and phytosanitary condition. The presence of surrounding trees, adequate spacing between selected individuals and site accessibility were also considered. Selected trees were marked and georeferenced using a GPS receiver, and needle-bearing branch tips were collected from each individual for subsequent DNA extraction. A total of 509 trees were sampled, comprising 54, 168, 66, 96, 40, 24, and 61 individuals from the provenance regions PNB1, PNB2, PNB3, PNB4, PNB5, PNB6 and PNB7, respectively. The geographical distribution of the individuals used for the analyses is shown in Figure 1. The map was generated using QGIS v3.44.7, with the ETRS89/PT-TM06 coordinate reference system (EPSG:3763) and OrtoSat2023 imagery as the background layer. The corresponding geographic coordinates, recorded for all sampled individuals, and elevation data, extracted from the 30-m Shuttle Radar Topography Mission (SRTM) dataset, are provided in Table S1.

**Figure 1.**
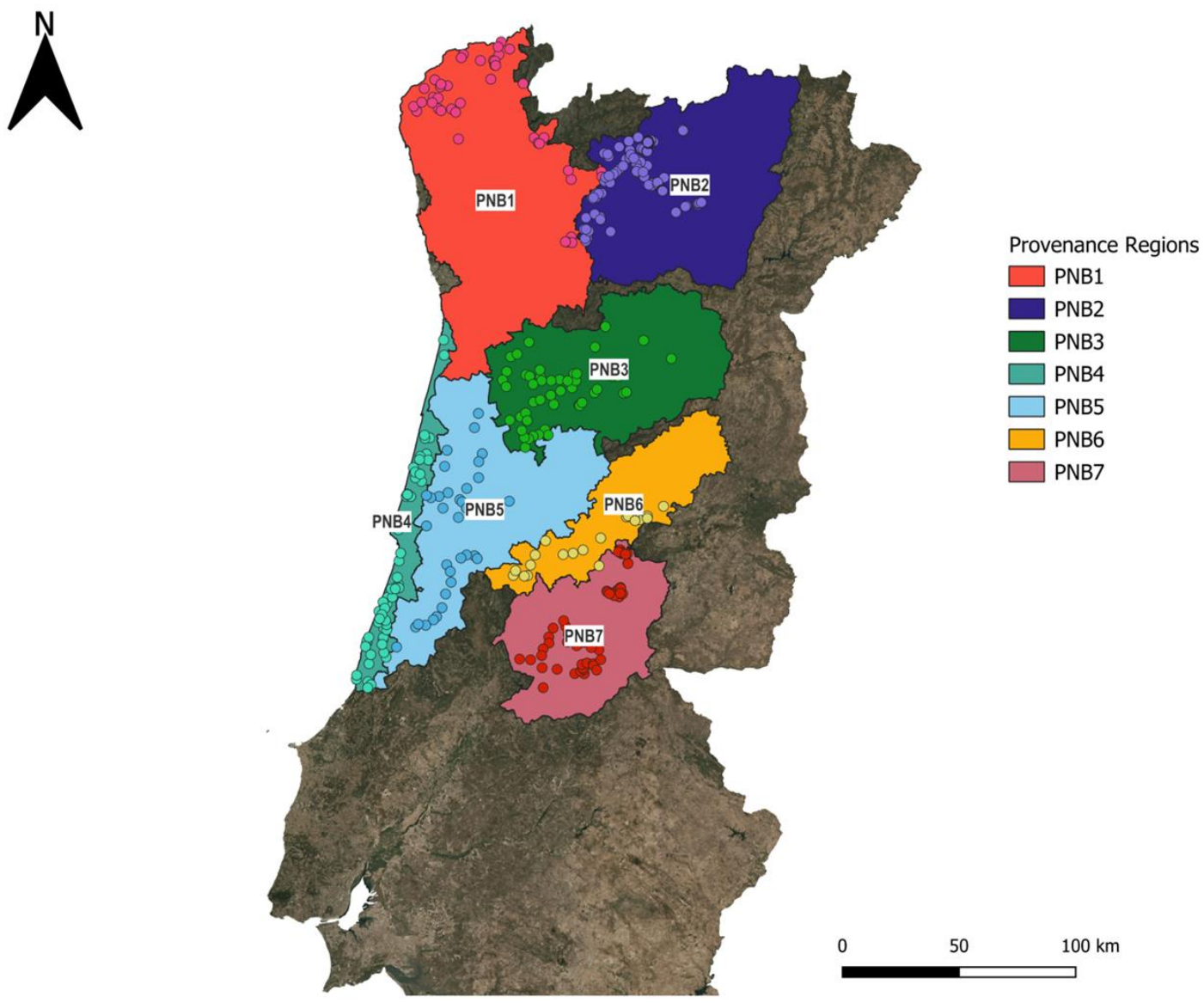
Geographic distribution of the 433 *P. pinaster* individuals included in the present study (dots) across the seven provenance regions (PNB1–PNB7; colored polygons) in mainland Portugal.

### Isolation and quantification of total genomic DNA

Needles sampled from trees at the different sampling sites were stored at −80 °C until genomic DNA extraction. Frozen needles were either ground in a mortar with liquid nitrogen or dehydrated for 1 h in a SpeedVac concentrator (SpeedVac Plus SC110A, Savant, NY, USA); the dried material was subsequently homogenised for 3 min in a SpeedMill Plus (Analytik Jena, Jena, Germany).

Given the large number of samples and the need for highly pure and concentrated DNA, two extraction approaches were used: commercial kits, following the manufacturers’ instructions—the innuPREP Plant DNA Kit (Analytik Jena, Jena, Germany) and the NZY Plant/Fungi gDNA Isolation Kit (NZYTech)—and a manual CTAB-based protocol (Inácio et al. 2026). The latter was used to obtain higher DNA concentrations.

For the CTAB-based extraction, genomic DNA was extracted using commercial CTAB lysis buffer (AppliChem LifeScience) at 65 °C for 3 h, followed by three to four chloroform:isoamyl alcohol (24:1, v/v) extractions at 13,200 rpm for 15 min at 4 °C. DNA was precipitated overnight at −20 °C with 0.6 volumes of isopropanol, washed twice with cold 76% ethanol/10 mM ammonium acetate (1:1, v/v), and air-dried. The genomic DNA was eluted in 1× TE buffer, pH 8.0 (AppliChem LifeScience).

All DNA samples were assessed and quantified using a NanoDrop One microvolume UV–Vis spectrophotometer (Thermo Fisher Scientific, Wilmington, MA, USA) and a Qubit 4 fluorometer (Thermo Fisher Scientific, Inc.; manufactured by Life Technologies Holdings Pte Ltd, Singapore). DNA with high quality and integrity was used for SNP genotyping using the Affymetrix Axiom 4TREE SNP array (Lab4gene, Portugal).

### SNP genotyping

Samples with a call rate of ≥80% were retained for further analysis. Genotyping statistics for all samples and SNPs were obtained using the Axiom Analysis Suite v5.1 (Thermo Fisher Scientific Inc., Waltham, MA, USA). The resulting numeric genotype matrix was imported into R v4.5.1 for further quality control (QC). First, individuals with ≥10% missing genotype calls were excluded. Subsequently, missing genotype rates were recalculated for each SNP, and *loci* with ≥5% missing data were removed. Finally, monomorphic SNPs were excluded, retaining only polymorphic SNPs for downstream analyses.

### Genetic structure and genetic diversity analyses

Population distribution was initially assessed through Principal Component Analysis (PCA) using the quality-control-filtered genotype matrix. PCA was performed in R using the *pcaMethods* package (ref), with the Nonlinear Iterative Partial Least Squares (NIPALS) algorithm (Stacklies et al., 2007) to accommodate missing genotype data without prior imputation. The first ten principal components (PCs) were calculated, and the proportion of variance explained by each component was determined from the corresponding R² values.

STRUCTURE v2.3.4 (Pritchard et al., 2000) was used to infer the population genetic structure. A first exploratory analysis was performed testing genetic cluster (K) numbers ranging from 1 to 5, with 10 independent iterations for each K, each using a burn-in period of 5000 steps followed by 50,000 Markov chain Monte Carlo (MCMC) iterations. The optimal K was estimated with STRUCTURE HARVESTER (Earl & vonHoldt, 2012) using the Evanno et al. (2005) ΔK method. Downstream processing, cluster alignment and visualisation of results were performed in R using the *pophelper* package (Francis et. al., 2017). For the selected K, a new STRUCTURE run was performed using a burn-in of 10,000 iterations and 100,000 MCMC iterations after burn-in, to obtain robust estimates of individual ancestry.

Arlequin v.3.5.2.2 was used to calculate population-level genetic diversity indexes, analysis of molecular variance (AMOVA), and pairwise *F*ST values to assess genetic differentiation between populations (Excoffier & Lischer, 2010).

### Comparative analysis with the previously described *P. pinaster* gene pools

To investigate the genetic relationships between the *P. pinaster* Portuguese provenance regions and the ten gene pools previously described by Olsson et al. (2025), the Portuguese genotype dataset and the dataset provided by those authors were merged. The ten gene pools correspond to Atlantic France, Atlantic Iberian Peninsula, Central Spain, Corsica, Fuencaliente, Morocco, North East, Point Cires, Southeastern Spain and Tunisia-Pantelleria (Olsson et al. 2025). Portuguese individuals were retained as seven separate provenance groups (PNB1–PNB7). As both datasets were generated using the same genotyping platform, SNP matching was performed using Affymetrix SNP identifiers and using the Axiom platform annotation file as a reference for allele information.

Markers with inconsistent or incomplete allele annotations were excluded from the comparative analysis. The two genotype datasets were then combined, and individuals with more than 10% missing genotypes, SNPs with more than 5% missing data, and monomorphic markers were excluded.

For the principal component analysis, the remaining missing genotype values were imputed with the mean dosage of the corresponding SNP across all individuals. The resulting matrix was centred and scaled before PCA using the prcomp() function in R.

### Resampling analyses

To assess the potential influence of unequal sample sizes on the inferred population distributions, additional PCA-based resampling approaches were implemented. This analysis focused on the seven Portuguese provenance regions, using a balanced sampling strategy in which the same number of individuals was randomly selected without replacement from each PNB, corresponding to the sample size of the smallest group. The procedure was repeated for 1,000 independent replicates using a fixed random seed to ensure reproducibility. This approach allowed the consistency and robustness of the observed population structure to be evaluated while minimising potential biases associated with differences in sample sizes.

A resampling procedure was also implemented to assess the stability of the inferred number of genetic clusters (K) in STRUCTURE under balanced sample sizes across populations. For each of the 50 resampled datasets, an equal number of individuals was randomly selected from each PNB. Each dataset was subsequently analysed using the same parameters described above. The resulting Q-matrices were processed in R using the *clue* package (Hornik, 2005) to align cluster labels across resampling. Individual ancestry coefficients (Q) were then averaged across the resampling in which each individual was included, generating consensus ancestry estimates used to construct population- and individual-level plots

### Detection of candidate *loci* under selection

To identify SNPs potentially subject to natural selection, the R package ‘pcadapt’ (Privé et al., 2020, Luu et al. 2017) was used, which detects genetic markers with atypical differentiation patterns in relation to the genetic structure of the analysed samples. The analysis was conducted using the genotype matrix previously used for assessing the genetic structure and genetic diversity analyses, previously subjected to quality control. Different K values (2, 5, and 10) were evaluated to test the robustness of candidate SNP identification across different numbers of principal components. A fixed random seed was used to ensure the reproducibility of the analyses. For each value of K, p-values were adjusted for multiple testing using the Benjamini–Hochberg procedure. SNPs with a false discovery rate (FDR) below 0.05 were considered statistically significant. SNPs showing significant associations across all five K values were retained as robust candidate loci.

Linkage disequilibrium (LD) pruning was performed to reduce redundancy among correlated SNPs prior to downstream analyses (Purcell, S., et al. 2007) using all individuals jointly, accounting for the genetic composition of the complete Portuguese sample and ensuring a consistent set of SNPs for the pcadapt analysis. Pairwise LD was estimated based on squared correlations *r*^2^ between genotype allele counts, rather than on physical distances between SNPs, as genomic positions are unavailable. SNP pairs with *r*^2^ ≥ 0.80 were considered to exhibit high LD. SNPs involved in high-LD pairs were subsequently filtered using a greedy heuristic procedure, which iteratively selected the SNPs to retain or remove, prioritising SNPs with higher genotype call rates, followed by the highest MAF and, ultimately, by alphabetic order of the SNP identifier. The pcadapt analysis was then repeated using the LD-pruned dataset, applying the same K values and statistical significance threshold. SNPs that remained statistically significant across all five K values in this second analysis were selected as the final set of robust candidate loci.

To describe the distribution of the candidate markers, alternate allele frequencies were calculated for each marker across the seven Portuguese provenances, based on genotype dosages representing the number of copies of the alternate allele. Alternate allele frequency was calculated as the sum of genotype dosages divided by twice the number of individuals with non-missing genotypes. To highlight the markers with the largest differences, the mean absolute difference in allele frequency between PNB2 and each of the other provenances was calculated for each marker. Allele frequency patterns were visualised as a heatmap generated in R with the ggplot2 package.

## Results

### Portuguese *P. pinaster* provenances are structured into four genetic clusters

The genotyping of the 509 individuals from the seven Portuguese provenances PNBs (PNB1–PNB7) yielded 10,109 high-confidence SNPs. After quality control, the final SNP dataset consisted of 6,647 polymorphic SNPs across 433 individuals.

The distribution of the Portuguese PNBs revealed by PCA shows low differentiation among PNBs, with no isolated clusters observed. Notably, PNB2 is situated further from the remaining PNBs along PC1 (Fig. 2). This structure remains consistent when tested for multiple subsamples of equal size, suggesting that it is not an artefact of the larger sample size of PNB2 (Supplementary Figure S1).

**Figure 2.**
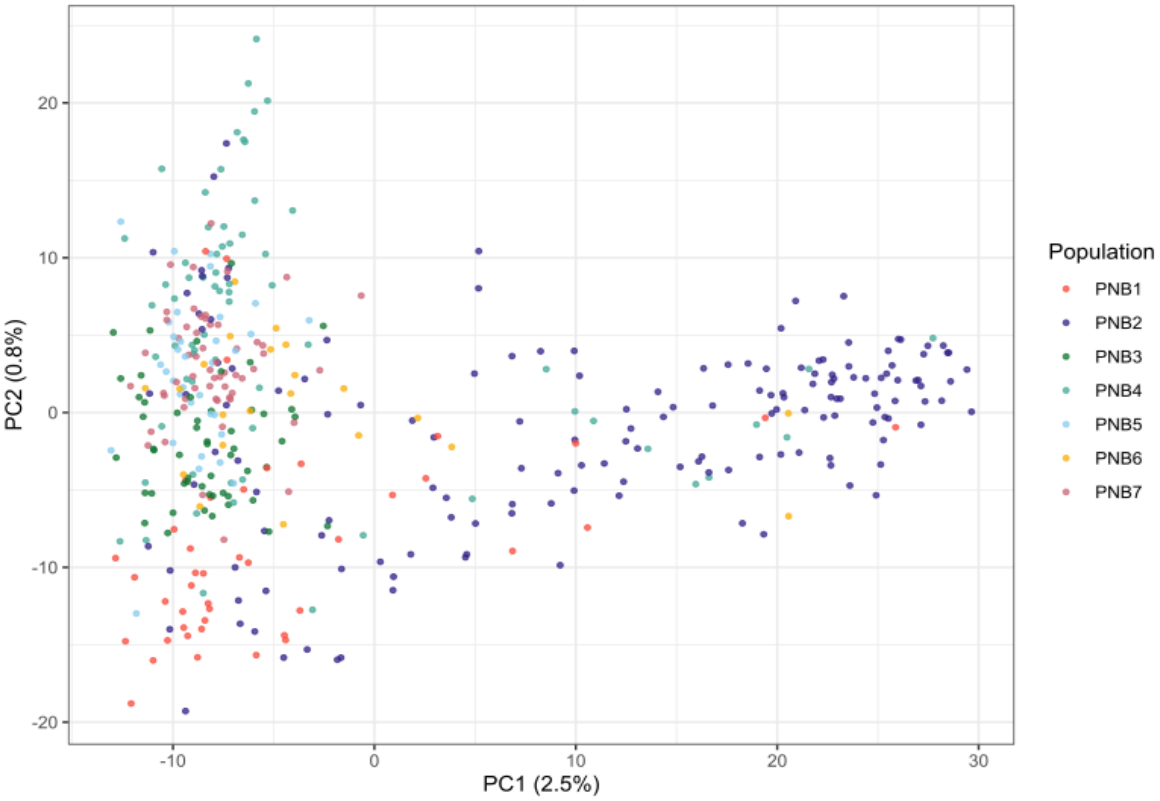
Principal component analysis (PCA) of individual samples from the seven Portuguese *Pinus pinaster* provenances (PNB1–PNB7) after quality control for 433 individuals and 6,647 SNPs

To further explore the genetic background relationships across the PNBs, a Bayesian-based population analysis was performed using STRUCTURE software to analyse the population structure of 433 samples. The maximum value for ΔK was at K=4 (Fig. 3), revealing the existence of four genetic clusters as the most likely genetic structure for the PNBs analysed (Fig. 4). The same four ancestry clusters were maintained when accounting for the unbalanced population size of each PNB (Supplementary Figure S2). Most individuals showed admixed ancestry, with no clear partition of clusters among provenances (Fig. 5). The dominant cluster was cluster 4, representing 36.9% of the genetic ancestry, followed by cluster 1 (29.8%), cluster 2 (18.7%), and cluster 3 (14.5%). Although genetic cluster 1 is present in all PNBs, it was predominant in PNB2, with 58% of individuals showing over 50% of this cluster contribution, and 42% with a more admixed ancestry. This suggests that two distinct ancestry patterns exist in this PNB.

**Figure 3.**
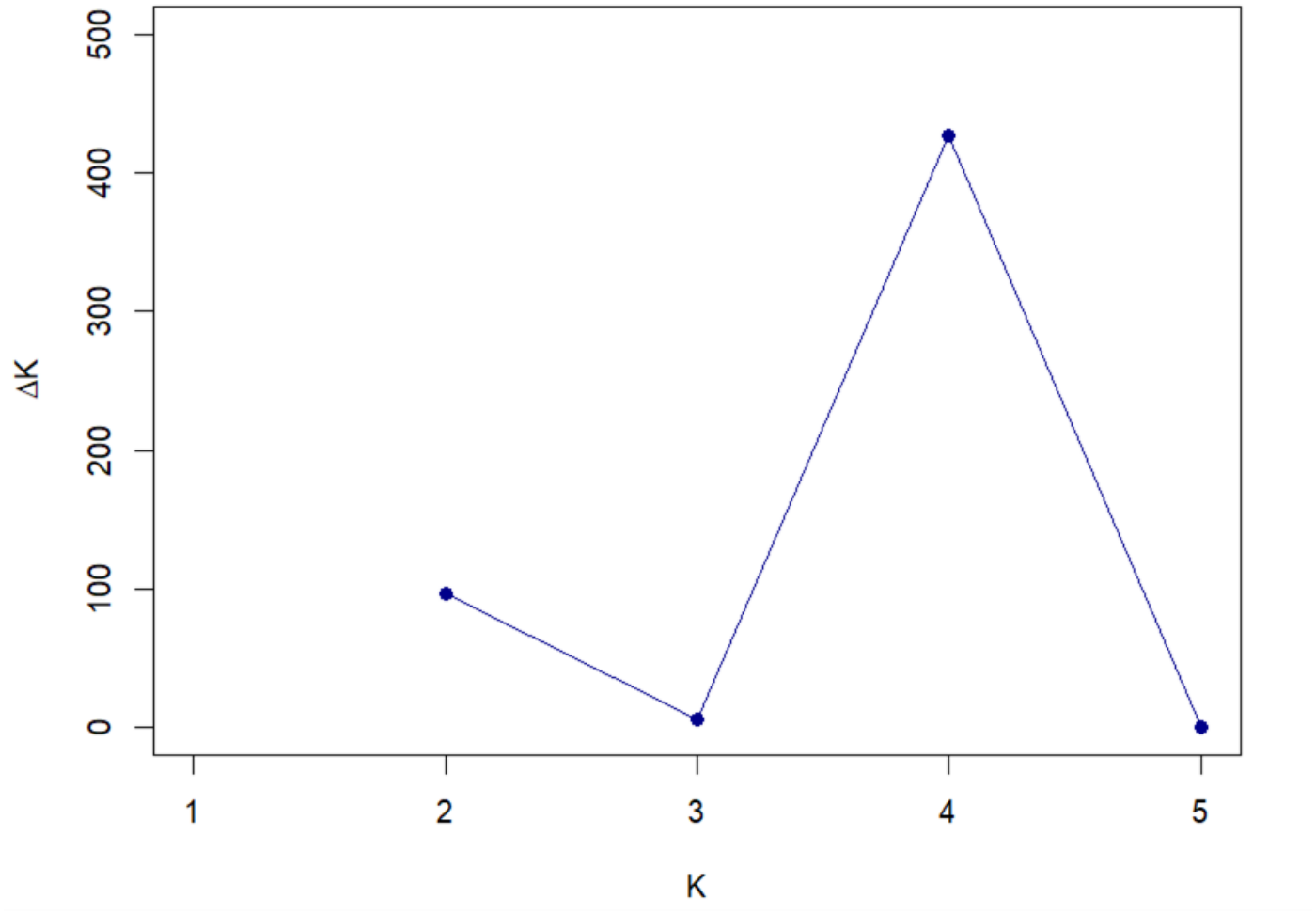
ΔK plotted against the number of putative genetic clusters (K = 1-5), calculated using Evanno’s method, for 433 populations using 6,647 SNPs, showing a distinct peak at K = 4.

**Figure 4.**
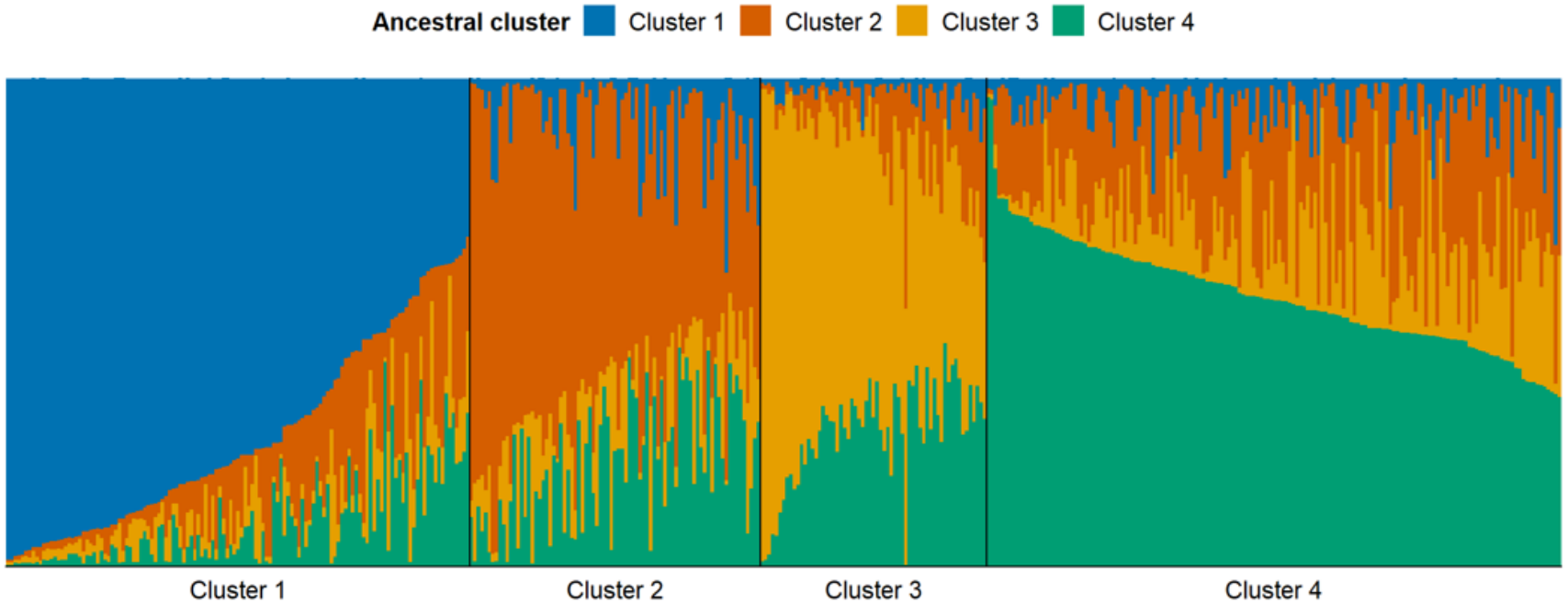
Individual ancestry barplot from STRUCTURE (K = 4, 10,000 burn-in, 100,000 MCMC repetitions). Each vertical bar represents one individual, with colours indicating inferred ancestry proportions (Q) across clusters over a dataset of 6,647 SNPs in 433 individuals, with LD pruning performed. Individuals are ordered by their inferred clustering, grouped by dominant cluster membership.

**Figure 5.**
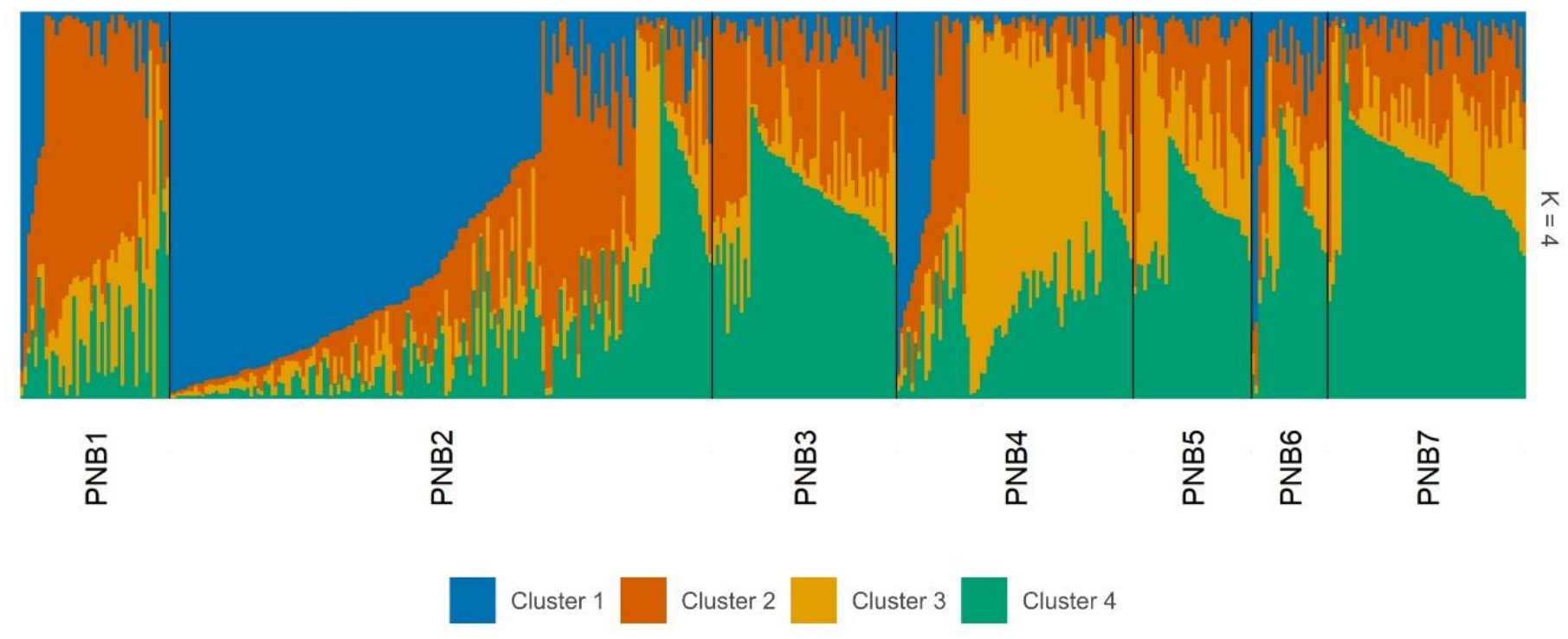
Individual ancestry barplot from STRUCTURE (K = 4, 10,000 burn-in, 100,000 MCMC repetitions). Each vertical bar represents one individual, with colors indicating inferred ancestry proportions (Q) across clusters over a dataset of 6647 SNPs in 433 individuals, with LD pruning performed. Individuals are grouped by population (separated by solid vertical borders) and sorted by dominant cluster membership within each group.

### Portuguese provenance regions show high genetic diversity and low overall differentiation

Genetic diversity was similar across the seven Portuguese provenance regions (Table1), with observed heterozygosity (HO) ranging from 0.281 in PNB2 to 0.315 in PNB6, and expected heterozygosity (HE) ranging from 0.284 in PNB2 to 0.308 in PNB6, with the population-specific inbreeding coefficient (FIS) ranging from −0.049 in PNB6 to −0.003 in PNB2, not significantly different from zero (Table 1), suggesting ongoing gene flow within PNBs with no evidence of inbreeding.

**Table 1.** Genetic diversity indices calculated for the seven Portuguese provenance regions. Sample size (N), mean of observed (H_O_) and expected (H_E_) heterozygosity across loci, and population-specific inbreeding coefficients (F_IS_) estimated over 10100 permutations.

| **Provenance Region** | **N** | **H<sub>O</sub> (mean ± SD)** | **H<sub>E</sub> (mean ± SD)** | **F<sub>IS</sub>** | **P (Random F<sub>IS</sub> ≥ Obs F<sub>IS</sub>)** |
|---|---|---|---|---|---|
| **PNB1** | 43 | 0.292 ± 0.170 | 0.290 ± 0.162 | -0.028 | 0.81 |
| **PNB2** | 156 | 0.281 ± 0.162 | 0.284 ± 0.162 | -0.003 | 0.56 |
| **PNB3** | 53 | 0.294 ± 0.173 | 0.289 ± 0.162 | -0.035 | 0.91 |
| **PNB4** | 68 | 0.290 ± 0.171 | 0.285 ± 0.161 | -0.048 | 0.988 |
| **PNB5** | 34 | 0.300 ± 0.167 | 0.299 ± 0.157 | -0.011 | 0.64 |
| **PNB6** | 22 | 0.315 ± 0.175 | 0.308 ± 0.154 | -0.049 | 0.83 |
| **PNB7** | 57 | 0.291 ± 0.170 | 0.288 ± 0.162 | -0.026 | 0.82 |

The overall genetic differentiation was low among PNBs, evidenced by the low pairwise FST values (ranging from 0.0011 between PNB6 and PNB3 to 0.01821 between PNB2 and PNB5; Table S7). Interestingly, PNB2 consistently exhibited the highest pairwise FST values when compared with other PNBs (0.0081 with PNB6 to 0.0182 with PNB5).

Consistent with the low FST estimates, AMOVA analysis suggests most of the genetic variation occurs within individuals, with only 1.09% attributable to differences among PNBs (Table 2). Although small, the component of variance among PNBs was significant (FST = 0.01092, P<0.0001), supporting a weak but detectable genetic structure, while the among-individual component was negative but close to zero and not significant (FIS = 0.02177, P = 0.99040), consistent with the low inbreeding in these PNBs.

**Table 2.** Analysis of molecular variance (AMOVA) across the seven Portuguese provenance regions (PNBs). F_ST_ = 0.011 (P < 0.0001), F_IS_ = −0.022 (P = 0.99), F_IT_ = −0.011 (P = 0.93)

| **Source of Variation** | **d.f.** | **Sum of squares** | **Variance components** | **Percentage of variation** |
|---|---|---|---|---|
| **Among PNBs** | 6 | 11793.766 | 9.67081 Va | 1.09 |
| **Among individuals within PNBs** | 426 | 364862.306 | -19.06386 Vb | -2.15 |
| **Within individuals** | 433 | 387367.000 | 894.61201 Vc | 101.06 |
| **Total** | 865 | 764023.072 | 885.21896 |  |

### Portuguese *P. pinaster* provenances fall into Atlantic gene pools

To identify the gene pools to which the samples included in this study belong, the data were compared with those published by Olsson et al. (2025), which cover 86 populations, 45 regions of provenance, and 10 gene pools, including two Portuguese populations, Ovar and Leiria, which are both integrated into the Atlantic Iberian Peninsula gene pool. These two populations are represented in the present dataset, falling, respectively, in the PNB4 and PNB5 regions.

The combination of datasets resulted in a matrix with 8,398 SNPs and 2,088 individuals, containing a proportion of 4.57% missing data. The quality control resulted in a combined genotype matrix with 1,697 individuals and 6,939 polymorphic SNPs (1.7% missing data). The PCA analysis suggests a very close proximity of the Portuguese samples PNB1–PNB7 to the Atlantic Iberian Peninsula and Atlantic France gene pools (Fig. 6). The first two components explained 10.84% of the genetic variation, indicating that a substantial proportion of the variation was distributed across additional components (Supplementary Table S2). To facilitate the comparison of the relative positions of the different groups within the PCA space, the mean PC1 and PC2 scores were calculated for each provenance, highlighting the differences in the relative positions of the groups (Fig. 4; Supplementary Table S3).

**Figure 6.**
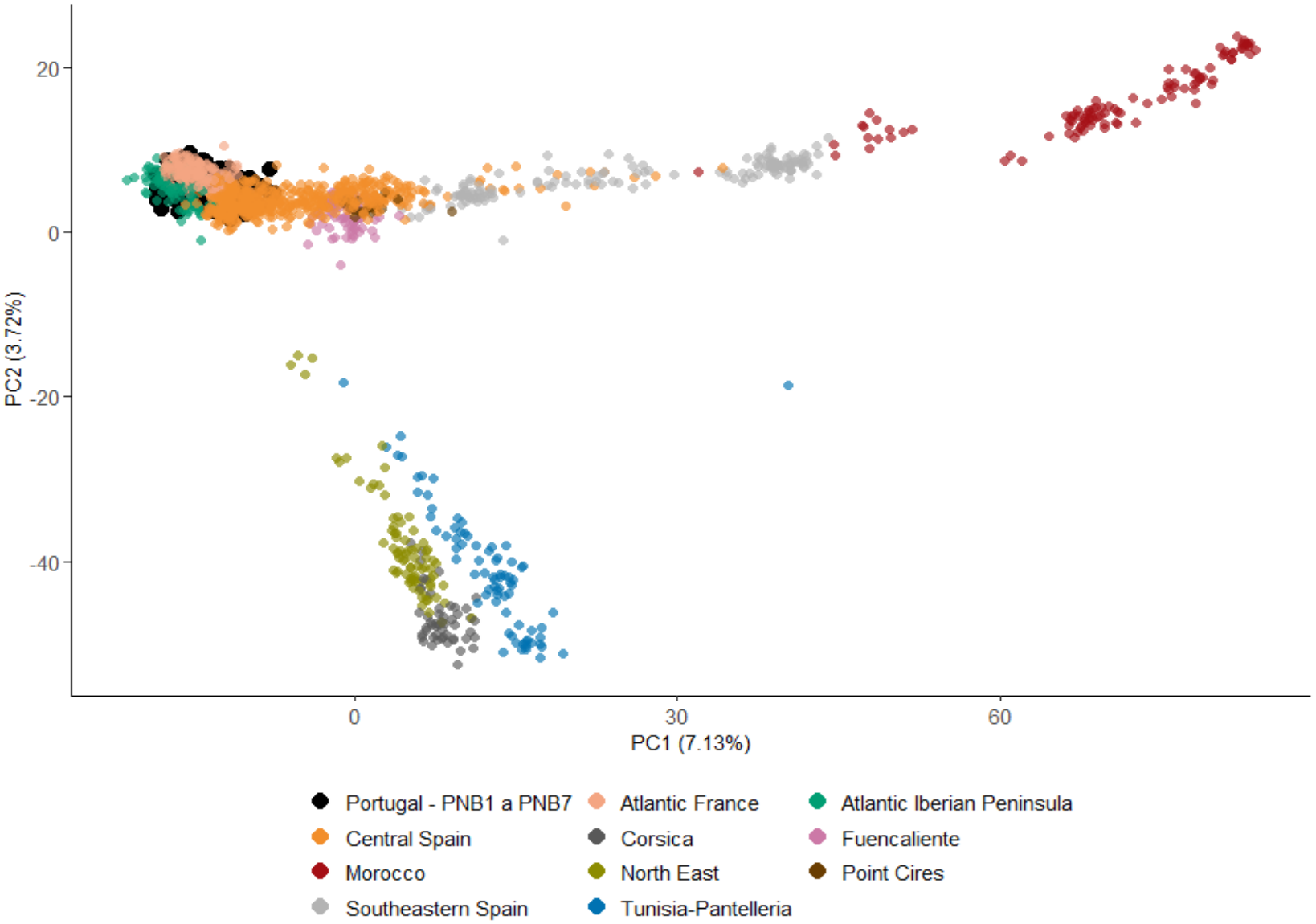
Principal component analysis (PCA) of individual samples from the seven Portuguese Pinus pinaster provenances (PNB1–PNB7) and the ten reference gene pools.

To further investigate the relative positions of the PNB1–PNB7 provenances in relation to the two geographically closest reference gene pools, Atlantic Iberian Peninsula and Atlantic France, a focused comparison of their group centroids was performed (Fig. 7).

**Figure 7.**
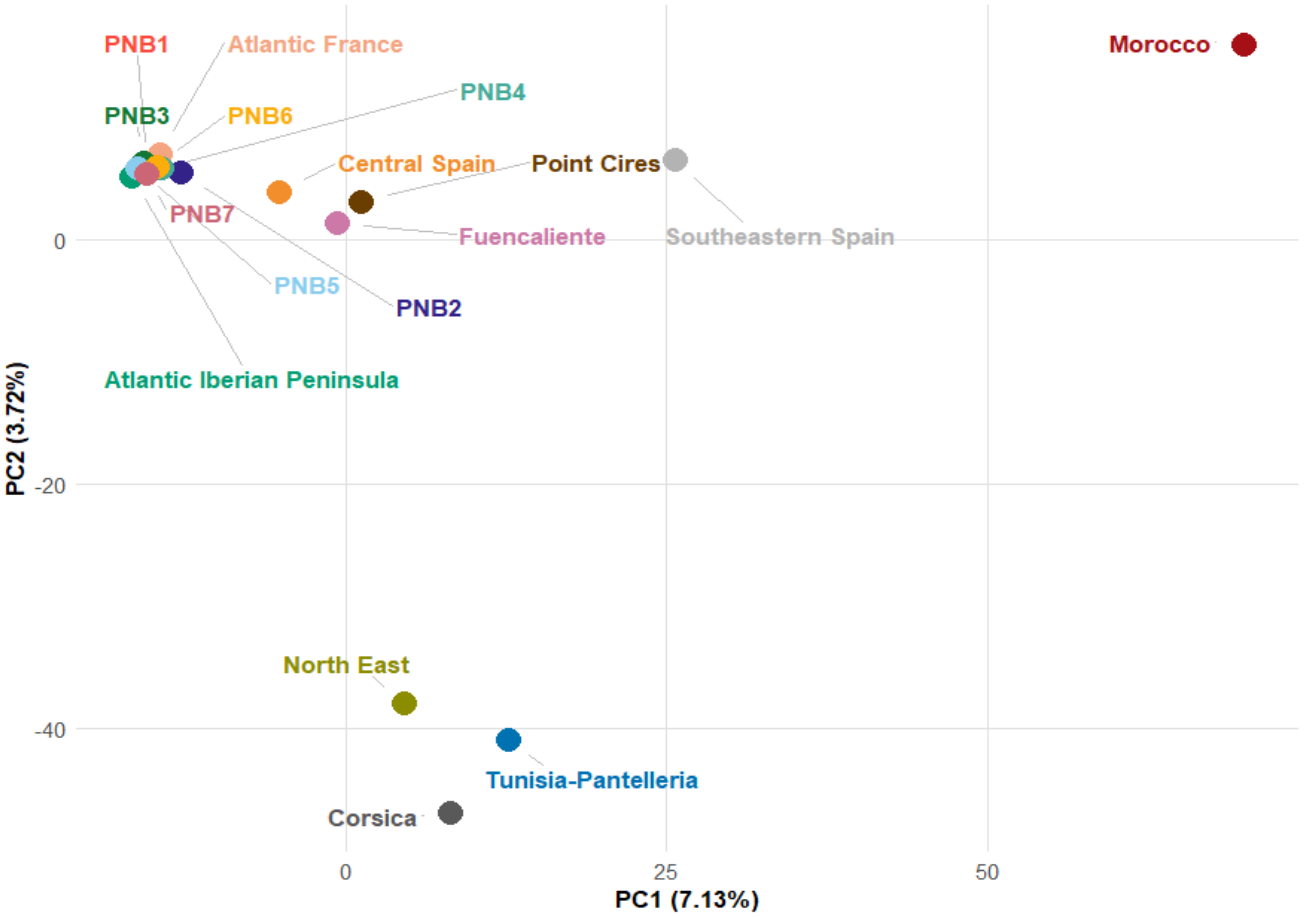
Principal component analysis (PCA) showing the mean PC1 and PC2 scores (group centroids) of the seven Portuguese provenances and the ten reference gene pools.

The PNB1, PNB5 and PNB7 provenances were closer to the Atlantic Iberian Peninsula than to Atlantic France, whereas PNB2, PNB3, PNB4, and PNB6 showed the opposite pattern (Fig. 8, Supplementary Table S4).

**Figure 8.**
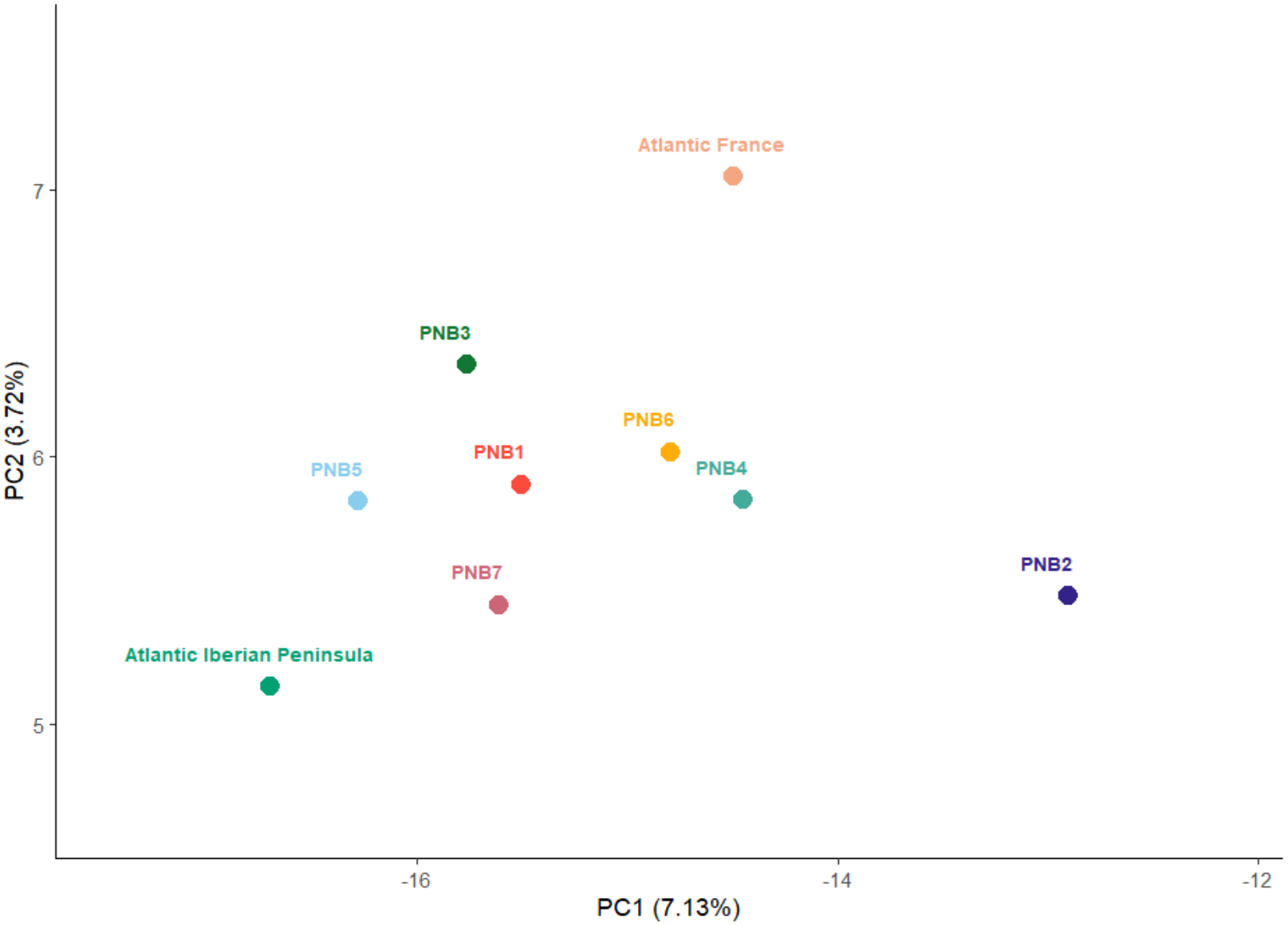
Principal component analysis (PCA) plot showing the mean PC1 and PC2 scores (group centroids) of the Portuguese provenances (PNB1–PNB7), Atlantic Iberian Peninsula and Atlantic France gene pools.

PNB2 showed the greatest Euclidean distance from both the Atlantic Iberian Peninsula (Fig. 9A) and Atlantic France gene pools (Fig. 9B) compared with the other PNBs. This observation holds when an equal sample size per group is considered, where PNB2 was the most distant provenance in 52% and 99.6% of the iterations when compared with the Atlantic Iberian Peninsula and Atlantic France gene pools, respectively (Supplementary Table S5), suggesting that the distance cannot be explained by the different number of individuals analysed per region of origin.

**Figure 9.**
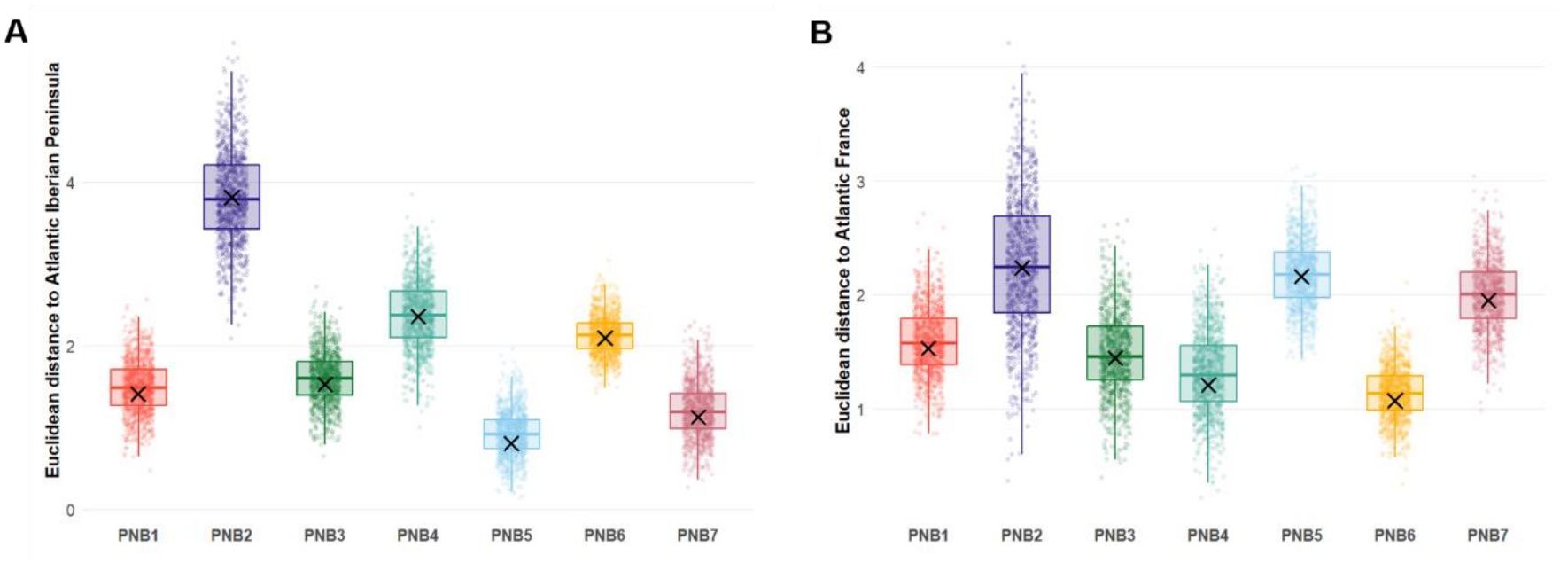
Euclidean distances between Portuguese provenance centroids and the two reference gene pools across 1,000 resampling iterations. (A) Atlantic Iberian Peninsula; (B) Atlantic France. Boxplots show the distribution of distances obtained using an equal sample size of 14 individuals per group. Black crosses indicate distances calculated from the original group centroids using all available individuals.

### Thirteen candidate SNPs detected under natural selection

To identify SNPs showing atypical differentiation relative to the overall population structure, potentially reflecting natural selection, a genome scan was performed using pcadapt. Using the full set of 6,647 SNPs, 49 SNPs were identified as consistently significant across all evaluated K values (FDR < 0.05). Given the shared ancestry components rather than clearly differentiated genetic groups observed across the seven Portuguese provenances revealed by STRUCTURE analysis, LD pruning was performed using all 433 individuals jointly. This procedure preserved 5,367 of the initial 6647 SNPs (80,74 %), and pcadapt analysis was repeated using this reduced dataset. Thirteen SNPs maintained statistical significance after correction for multiple testing in all tested K configurations (Table 3).

**Table 3.** Robust candidate SNPs identified by pcadapt across all five K values tested (K = 2, 5, 10), following LD pruning. SNPs with a false discovery rate (FDR) below 0.05 were considered statistically significant.

| **SNP ID** | **FDR_K2** | **FDR_K5** | **FDR_K10** |
|---|---|---|---|
| **snp1** | 1.54E-04 | 5.34E-04 | 6.79E-06 |
| **snp2** | 7.49E-17 | 5.91E-15 | 2.05E-13 |
| **snp3** | 4.00E-05 | 3.66E-04 | 4.80E-04 |
| **snp4** | 6.17E-07 | 2.05E-06 | 3.35E-05 |
| **snp5** | 6.97E-03 | 7.42E-03 | 1.14E-04 |
| **snp6** | 7.79E-06 | 1.61E-05 | 6.97E-04 |
| **snp7** | 1.14E-03 | 5.77E-03 | 1.84E-03 |
| **snp8** | 2.40E-02 | 9.52E-03 | 1.76E-02 |
| **snp9** | 6.15E-05 | 1.10E-04 | 3.67E-03 |
| **snp10** | 8.00E-05 | 3.06E-04 | 2.74E-03 |
| **snp11** | 4.14E-06 | 7.74E-06 | 6.46E-05 |
| **snp12** | 2.72E-05 | 1.24E-05 | 8.33E-05 |
| **snp13** | 5.47E-06 | 1.61E-05 | 3.45E-05 |

To characterise the 13 candidate SNPs across the seven Portuguese provenances, alternate allele frequencies were compared among provenances. Mean alternate allele frequencies of the 13 candidate SNPs ranged from 0.094 to 0.918 among SNPs (Supplementary Table S6). Allele frequency patterns across the seven provenances are shown in Figure 10, where the six SNPs with the largest mean absolute differences between PNB2 and the other provenances are highlighted. Ten SNPs showed consistently higher (n = 5) or lower (n = 5) frequencies in PNB2 than in all other provenances, while the remaining three varied in direction among provenances (Fig. 10, Supplementary Table S6).

**Figure 10.**
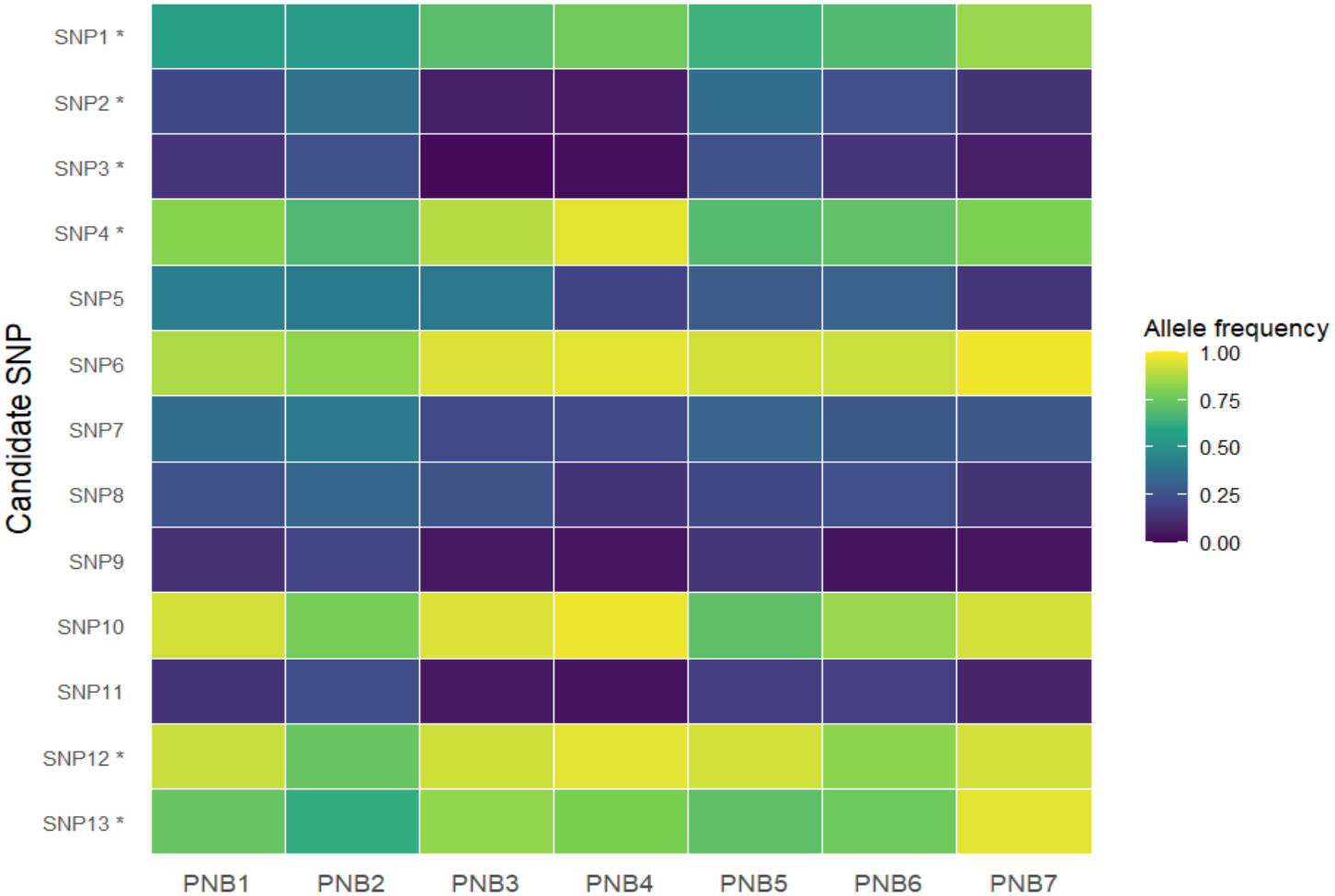
Allele frequencies of the robust candidate SNPs in PNB2 and the remaining Portuguese provenances. Asterisks indicate the six SNPs showing the largest mean absolute allele frequency differences between PNB2

## Discussion

*Pinus pinaster* is an economically important species in Portuguese forestry, yet its genetic composition has been poorly characterised with genome-wide data. The range-wide genetic baseline recently assembled by Olsson et al. (2025) using the same Axiom 4TREE array as used in this study only included 22 Portuguese individuals, all from a single commercial seed lot. By analysing 433 trees from naturally regenerated stands in the seven provenance regions, we provide here the most extensive genomic assessment of Portuguese *P. pinaster* to date and place it within the European framework.

Our results show that the *P. pinaster* trees sampled across the seven Portuguese regions of provenance belong to the Atlantic gene pools described by Olsson et al. (2025), and do not form a distinct Portuguese gene pool. Their distances to the Atlantic Iberian Peninsula and Atlantic France centroids were of the same magnitude as the distance separating these two gene pools, indicating that the Portuguese material occupies a zone of overlap between them rather than being clearly assignable to either. This agrees with earlier work reporting low differentiation among Portuguese stands and no clear geographical pattern (Ribeiro et al., 2001). It is also consistent with the history of the species in Portugal, where expansion beyond its coastal range and large-scale twentieth-century afforestation relied largely on reproductive forest material of Atlantic origin (Ribeiro et al., 2001).

The relative proximity of each provenance to the two Atlantic gene pools should nevertheless be interpreted with caution. Only PNB4, PNB5, PNB6 and PNB7 showed a clear preference, whereas PNB1 and PNB3 were almost equidistant from both reference gene pools, while PNB2 was the most distant from the two gene pools. The 443 Portuguese individuals analysed here exceed the existing Atlantic Iberian sample more than fivefold, which illustrates how much this study improves the representation of Portuguese genetic resources.

The high genetic diversity and low overall differentiation found in the Portuguese provenance regions are consistent with the weak genetic structure observed. The heterogeneous ancestry, with many individuals showing mixed membership to four components, not clearly partitioned among provenances, points to admixture within regions rather than differentiation between them. This pattern is expected for a wind-pollinated, long-lived conifer with high potential for gene flow, and it is reinforced by the movement of reproductive material during the nineteenth and twentieth centuries, which would have homogenised stands that were originally more differentiated (Ribeiro et al., 2001).

Differentiation among Portuguese regions was also about half the value reported for regions of provenance within gene pools across the species range (FST = 0.024; Olsson et al., 2025).

The main exception to this homogeneity was PNB2, which lay furthest from the other provenances of the Portuguese material, as well as from both Atlantic gene pools and two distinct ancestry patterns. These patterns, with individuals showing a strong predominance of genetic cluster 1 and others displaying a more admixed ancestry, can not be explained by, for example, the existence of a spatial subdivision within the provenance, as those individuals are found at the same geographic location. Instead, this pattern may reflect differences in the individual genetic ancestry, potentially associated with the origin and establishment history of individual trees. Alternatively, some individuals may derive from a source that is not represented in the current baseline. In light of the finding by Olsson et al. (2025) that when the true origin is missing from the baseline, individuals are assigned to the genetically closest region represented, sometimes with high probability.

Despite the weak genome-wide differentiation among the seven Portuguese provenances, some genomic regions may exhibit differentiation patterns that deviate from the overall population structure, as 13 SNPs were identified as outliers. Interestingly, five of these were also identified as common outliers by different gene-environment association methods in this species (Archambeau, 2026), supporting the potential relevance of these *loci* in adaptive processes. This is consistent with several other studies in this species that report associations between genetic variation and climatic variables (Jaramillo-Correa et al., 2015; Solé-Medina et al., 2025). These findings show that adaptive differentiation may occur in specific genomic regions even without strong genome-wide population structure. Furthermore, ten of these 13 SNPs showed consistently higher or lower alternate allele frequencies in PNB2 than in the other provenances, suggesting provenance-specific variation. Although the functional significance remains to be established, their frequency patterns highlight potential differences in adaptive genetic variation among Portuguese provenances.

## Conclusions

This study suggests that genetic diversity found in the Portuguese provenance regions is not strongly structured by provenance and highlights the importance of considering variation both within and among regions when characterising the genetic resources available. Nevertheless, the identification of 13 candidate SNPs showing atypical differentiation suggests that potentially adaptive genetic variation may exist despite the weak genome-wide structure. PNB2 is particularly noteworthy, as it exhibits a distinctive allele-frequency profile at some of these candidate *loci*, in addition to harbouring a genetic component that is rare or absent in the other provenances, potentially representing a distinct contribution to the overall diversity. From a breeding perspective, these results provide a valuable foundation for the subsequent integration of genomic data with *P. pinaster* traits of interest in Portugal.

## Acknowledgments

This work was funded by Integrated Project RN21 – Innovation in the Natural Resin Value Chain to Strengthen the National Bioeconomy, funded by the Environmental Fund through Component 12 – Promotion of a Sustainable Bioeconomy (Investment TC-C12-i01 – Sustainable Bioeconomy, Calls No. 01/C12-i01/2021 and No. 01/C12-i01/2022), using European funds allocated to Portugal via the Recovery and Resilience Plan (RRP) under the European Union’s (EU) Recovery and Resilience Facility (RRF)—part of the NextGenerationEU initiative.

The authors also acknowledge FCT for the VI CEEC individual salary grant (https://doi.org/10.54499/2022.02674.CEECIND/CP1715/CT0008) and for the AVV doctoral grant (https://doi.org/10.54499/2025.01532.BD), and for the following centre grants: BioISI - Biosystems and Integrative Sciences Institute Centre (https://doi.org/10.54499/UID/04046/2025). LEAF - Linking Landscape, Environment, Agriculture and Food (https://doi.org/10.54499/UID/04129/2025); Green-it Bioresources for Sustainability R&D Unit (https://doi.org/10.54499/UID/04551/2025; https://doi.org/10.54499/UID/PRR/04551/2025.

The authors thank Alzira Ramos and João Limão for their support with the construction of the map using QGIS.

---

**Supplementary Figure S1.**
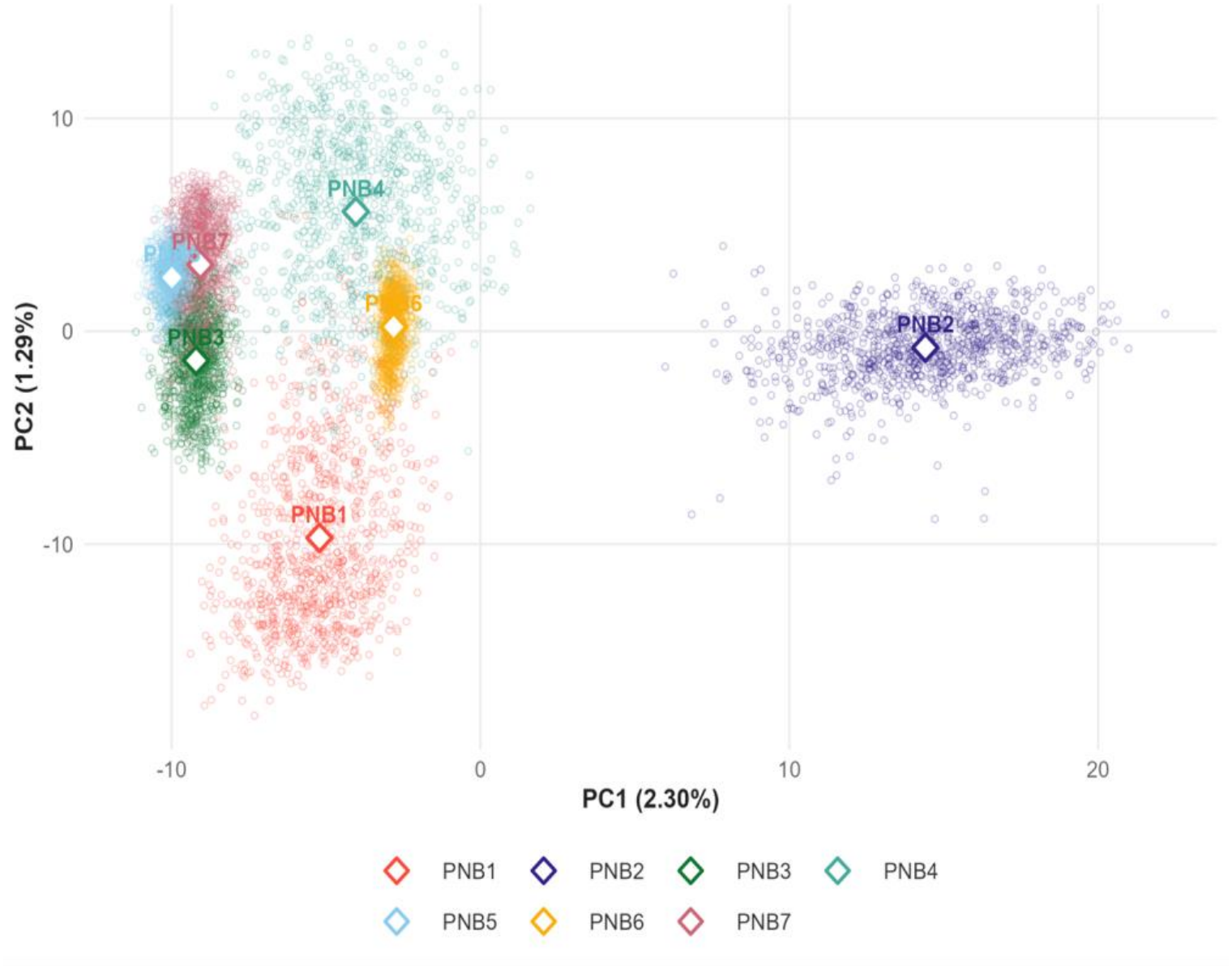
Balanced-resampling principal component analysis (PCA) of seven Portuguese Pinus pinaster provenances (PNB1–PNB7) across 1,000 replicates with equal sample sizes per provenance. Diamonds with colored outlines indicate the mean centroid across replicates.

**Supplementary Figure S2.**
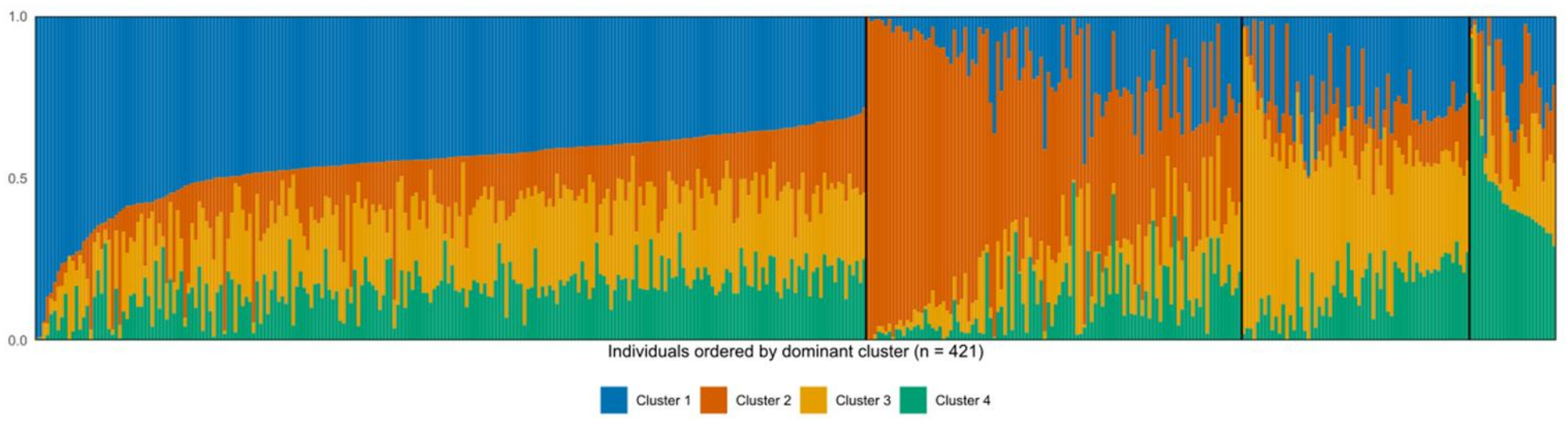
Consensus STRUCTURE bar plot from 50 balanced resamples (K = 4). Each vertical bar represents one individual, with colors indicating mean inferred ancestry proportions (Q) across replicates; individuals are ordered by dominant cluster membership (with solid vertical lines marking cluster boundaries) rather than by population.

